# Preserved vitality masks metabolic alterations during *Escherichia coli* infection in *Galleria mellonella* larvae

**DOI:** 10.64898/2026.12.10.772819

**Authors:** Bartłomiej Dudek, Zuzanna Stępnicka, Joanna Czajkowska, Weronika Skorupińska, Malwina Brożyna, Adrian Wiater, Eva Krzyżewska-Dudek, Marta Książczyk, Wojciech Wojtowicz, Piotr Młynarz, Adam Junka

**Author notes:** These authors contributed equally to this work (Bartłomiej Dudek, Zuzanna Stępnicka).

## Abstract

The absence of visible deterioration does not necessarily imply metabolic stability during infection. Yet how closely observable physiological condition reflects the metabolic state of an infected host remains unclear. We examined this relationship in *Galleria mellonella* larvae challenged with two *Escherichia coli* inocula (10⁵ or 10⁶ colony-forming units per larva). Over five days, we assessed survival status and a ten-point vitality score encompassing mobility, melanization, turgor, and responses to stimuli, and profiled 28 metabolites in independently sampled larvae using proton nuclear magnetic resonance spectroscopy. Larvae receiving the lower inoculum largely maintained high vitality scores despite marked metabolic alterations.

Adenosine diphosphate abundance reached 59 times the control level on day 5, while citrate, fumarate, histidine, asparagine, and phospholipid-related metabolites were reduced at multiple sampling times. Higher-dose samples included severely impaired and deceased larvae, particularly during the first three days. Tyrosine was markedly depleted in both surviving and deceased higher-dose larvae, whereas leucine, isoleucine, and dimethylamine were elevated particularly in deceased individuals. Dimethylamine was also detected in complementary *in vitro* model, *E. coli*-L929 fibroblast co-culture, when bacterial proliferation coincided with a marked reduction in fibroblast viability and morphological evidence of cell damage. Although whole-larva extracts do not distinguish host-derived from bacterial metabolites, these findings demonstrate that substantial infection-associated metabolic changes can occur despite largely preserved observable vitality. Phenotypic condition and metabolic status are therefore distinct, complementary measures of the host response to bacterial challenge.

**Author summary:** An infected animal may appear well even when its metabolism has changed substantially. How much, then, can outward signs tell us about infection? We tested this in larvae of the greater wax moth, *Galleria mellonella*, after giving them either a lower or a higher dose of *Escherichia coli*. Over five days, we assessed survival, movement, changes in body color and firmness, and responses to stimulation. We also measured 28 small molecules involved in metabolism in larvae collected at each time point. Larvae given the lower dose generally retained high vitality scores, yet their metabolic profiles differed substantially from controls, one molecule involved in energy metabolism was nearly 60 times more abundant on day five. The higher dose was associated with greater loss of vitality and more deaths in early samples, together with a different pattern of metabolic changes. We also detected dimethylamine in infected larvae and in a separate experiment combining bacteria with mammalian cells. Our results show why observing an infected host and measuring its metabolism can tell different, complementary parts of the same story.

## Introduction

Infection is a dynamic process shaped by microbial activity and host responses. Pathogen burden, clinical manifestations, and infection outcome are connected but not necessarily directly scaled [1]. Early metabolic changes may occur without corresponding, observable signs, making clinical presentation an incomplete reflection of the biological processes associated with infection at the first stage of this process. Biofilm-associated infections in non-healing wounds illustrate this discrepancy: persistent microbial activity and inflammation may impair tissue repair without producing the pronounced clinical signs characteristic of acute infection [2,3]. These observations raise the following question: to what extent does the observable condition of an infected organism reflect its underlying physiological and metabolic state?

One approach to addressing this question is to use model organisms such as *Galleria mellonella* larvae, which allow controlled microbial challenge and assessment of physiological condition and survival at successive time points [4]. Larvae innate immune system combines cellular and humoral defenses, including phagocytosis and antimicrobial peptide production, with selected functional parallels to mammalian innate immunity [5–7]. Beyond survival, such features as melanization, mobility, turgor, and responses to stimuli allow a more detailed assessment of observable physiological conditions. Also, recent advances in genome sequencing, transcriptomics, and proteomics have expanded our understanding of *G. mellonella* biology, including its molecular responses to infection [8,9].

Previous studies in *G. mellonella* have documented metabolomic changes associated with immune priming, infection, and post-mortem tissue degradation [10–12]. However, the relationship between infection-associated metabolic changes and observable physiological conditions over time in larvae remains incompletely understood. Interpreting this relationship is challenging because whole-larva extracts contain metabolites derived from both host and microbial processes, making their biological origins and significance difficult to distinguish and establish [12]. Comparisons between surviving and deceased larvae introduce further complexity, as post-mortem autolysis and continued microbial activity may alter metabolic profiles independently of processes preceding death [13]. Whether selected changes are also detectable in a mammalian cell-bacterium system remains uncertain.

To investigate these relationships, we infected *G. mellonella* larvae with two different initial inocula of *E. coli*. Over five days, we assessed physiological condition using a composite vitality scale (*Galleria mellonella* Vitality Scale - GAME-VIS) [14] and recorded survival status, while collecting separate larvae at successive time points for ¹H NMR-based metabolomic profiling. We examined metabolic differences across inoculum doses and sampling times, including comparisons between surviving and deceased larvae. A complementary co-culture model involving the same *E. coli* strain and murine L929 fibroblasts was used to investigate whether selected metabolic changes could also be detected in a mammalian cell-bacterium system. Our primary aim was to examine how infection-associated metabolic changes relate to physiological condition and survival, including when observable signs of deterioration are minimal.

## Results

### *Escherichia coli* infection in *Galleria mellonella* larvae changes their physiological state monitored through the vitality scale

Infection with two inocula of *E. coli* produced distinct patterns of mortality and physiological condition in larvae of the Low Dose Group (later referred to as **LDG**) compared to the High Dose Group (later referred to as **HDG**) (**Figure 1**). Among larvae sampled on the first day, there was only 1 deceased larva in LDG (n=6), compared to 5 deceased larvae in HDG (n=6). In HDG on days 2 and 3 there were 4 and 1 deceased larvae, respectively. (**Figure 1A**). No control larvae died. Beyond survival, physiological condition of larvae was assessed using a 10-point *Galleria mellonella* Vitality Scale (GAME-VIS) incorporating mobility, melanization, turgor, and response to stimuli (**Figure 1C-D, Supplementary Data: Movie 1-9**) [14]. LDG larvae generally maintained high vitality scores (6-9), except for a single deceased individual (score 0). In contrast, HDG larvae sampled on days 1-4 exhibited scores 0-5, whereas those sampled on day 5 scored 8-9 (**Figure 1B**). All (n=40) control larvae maintained maximum scores throughout the experiment (**Figure 1B, E-F**). Analysis of individual vitality parameters revealed differences across sampling times. In the HDG, responses to stimuli reached levels of control group by day 4, followed by melanization and turgor on day 5, whereas reduced mobility persisted longest (Figure **1C-D**).

**Figure 1.**
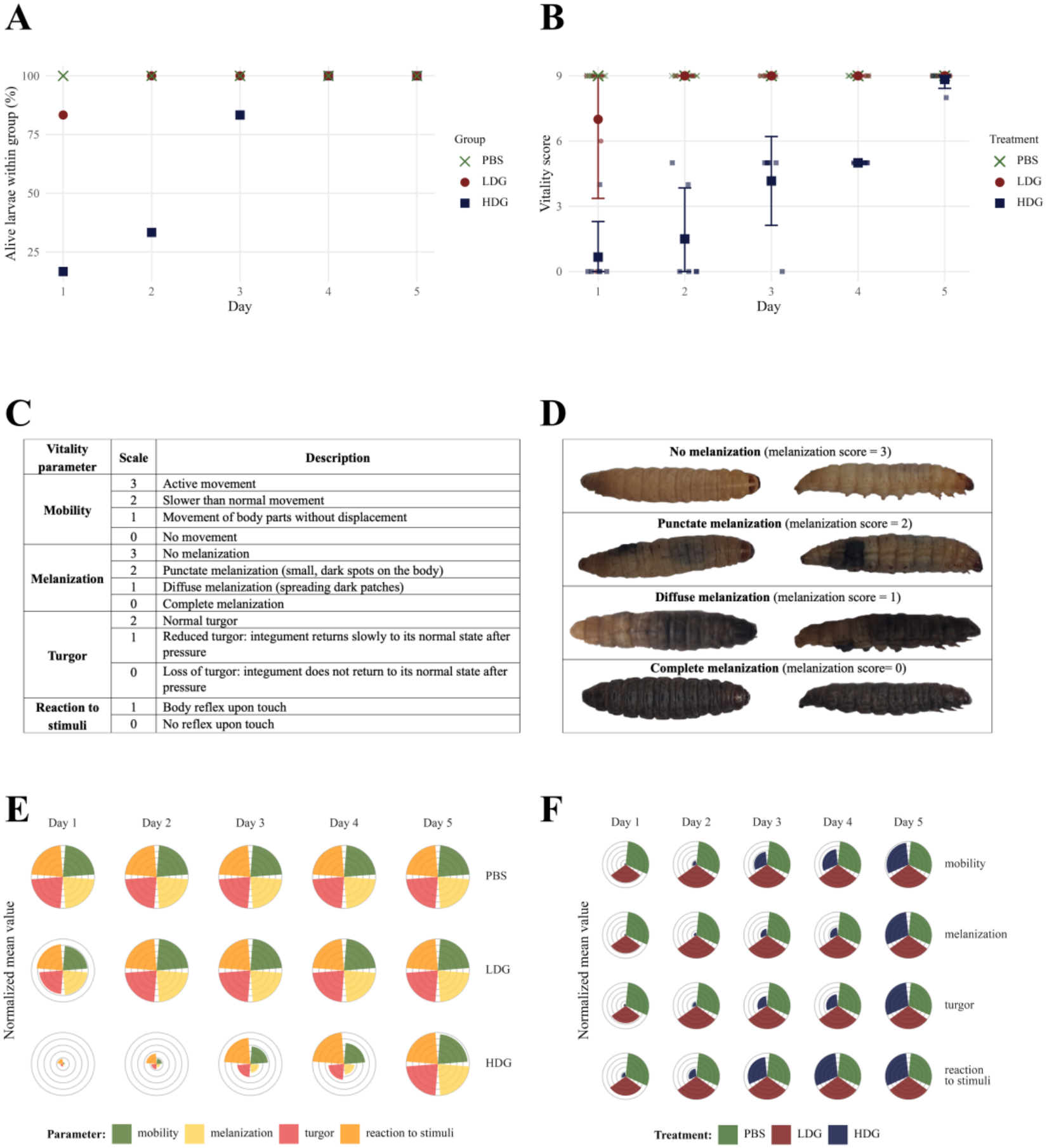
Survival status and physiological condition of *G. mellonella* larvae during five days of *E. coli* infection. **(A)** Percentage of living larvae in successive sampling groups. **(B)** Mean vitality scores with individual values, and standard error of the mean **(C)** Composite vitality scoring system (0-9 points). **(D)** Representative dorsal (left) and lateral (right) views of larvae illustrating melanization scores. **(E)** Petal plots showing the four vitality parameters across experimental groups and sampling days. **(F)** Comparison of individual vitality parameters between groups over time. (**LDG**, low-dose group; **HDG**, high-dose group; **PBS**, phosphate-buffered saline). Group sizes for panels **A-B and E-F**, per sampling day: **PBS**, n = 8; **LDG**, n = 6; **HDG**, n = 6 (except day 4, n = 5).

### *Escherichia coli* infection alters metabolic profiles in *Galleria mellonella* larvae with differing physiological condition and survival status

Using ¹H NMR, we analyzed levels of 28 metabolites in sham, untreated, PBS-injected, and *E. coli*-infected *G. mellonella* larvae (**Figure 2**, **Figure 3**). Untreated and PBS-injected larvae showed no major differences in their metabolic profiles (**Supplementary Data: Figure 1, 2**). Therefore, PBS-injected larvae served as the reference group for subsequent comparisons (**Figure 2**). In surviving LDG larvae, ADP levels were significantly elevated, compared to the control group at all sampling times - from a 3.8-fold increase on day 2 (p = 0.003) to a 59-fold increase on day 5 (p=0.004) (**Figure 2**, **3C, Supplementary Data Table 3**). Dimethylamine and phenylalanine were also elevated, reaching up twice the control levels, with significant differences on day 2 (p=0.039) and days 1, 2 and 4 (p=0.008; p=0.005; p=0.019), respectively (**Figure 2**, **3C, Supplementary Data Table 3**). Isoleucine and leucine levels were significantly increased during the first 2 days and then returned to the control group levels by day 3. Conversely, asparagine, citrate, fumarate, glutamine, histidine, O-phosphocholine, O-phosphoethanolamine, and putrescine showed significant reductions for at least 3 consecutive sampling days, whereas levels of glycerol and serine were also decreased relative to the controls, but with no statistical significance (**Figure 3C, Supplementary Data Table 3**). Proline level was significantly decreased in live larvae in LDG group on days 1, 2, 4 and 5 (**Figure 2, 3C, Supplementary Data Table 3**). The single deceased LDG larva sampled on day 1 exhibited a more pronounced reduction in fumarate (approximately 14-fold versus 4.5-fold compared to sham control) and increase in dimethylamine (approximately 7-fold versus 2-fold) than surviving LDG larvae sampled on the same day (**Figure 2**). In the HDG, metabolic changes (relative to the controls) were more variable and also generally did not exceed 2-fold on days 4-5. Most changes followed the same directions as in the LDG, except for asparagine and glutamine, which were predominantly elevated in the HDG but decreased in the LDG. Most HDG larvae sampled on days 1-3 were deceased and several metabolites showed larger deviations from control levels in deceased than in surviving larva. For example, betaine remained approximately 2-fold or more elevated in surviving HDG larvae and reached nearly 8-fold in the deceased larva sampled on day 3 (**Figure 2**). In the HDG, tyrosine levels were more than 21-fold lower in surviving larvae and 50-fold lower in deceased larvae than in controls. Low tyrosine levels persisted until day 3 in all HDG larvae, whereas in LDG it returned to control levels by day 2. Deceased HDG larvae also exhibited elevated dimethylamine, isoleucine, leucine, and phenylalanine levels, particularly on days 1 and 2 (**Figure 2**).

**Figure 2.**
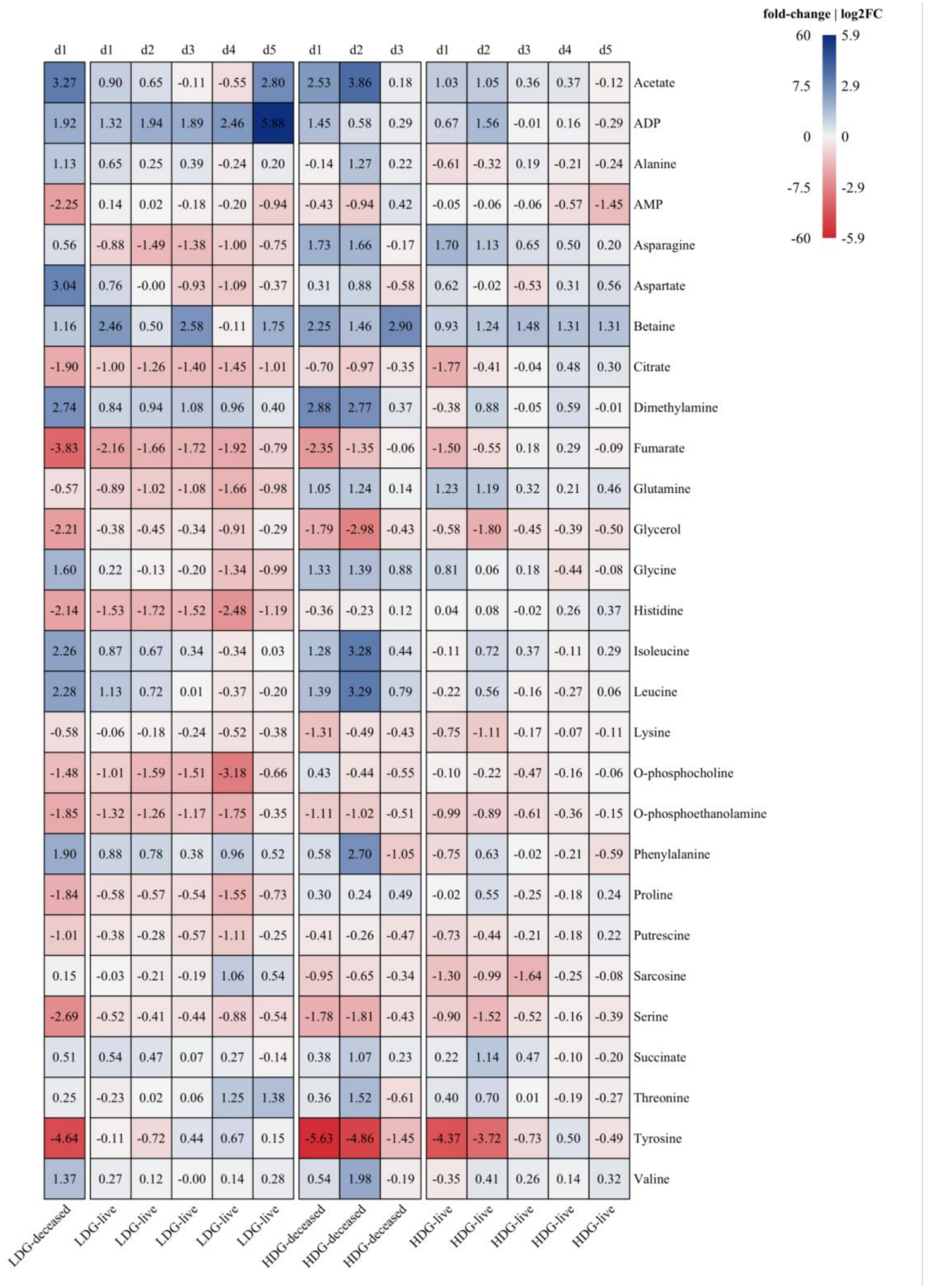
Heatmap showing metabolites changes (expressed as log_2_) in Low Dose Group (LDG) and High Dose Group (HDG) compared to metabolome of larvae injected with phosphate buffer solution (PBS). Treatment groups had been further stratified based on whether larva was alive or not. This resulted in a small sample size in LDG day 1-dead (n=1), HDG day 1-alive (n=1), HDG day 2-alive (n=2), HDG day 3-dead (n=1).

**Figure 3.**
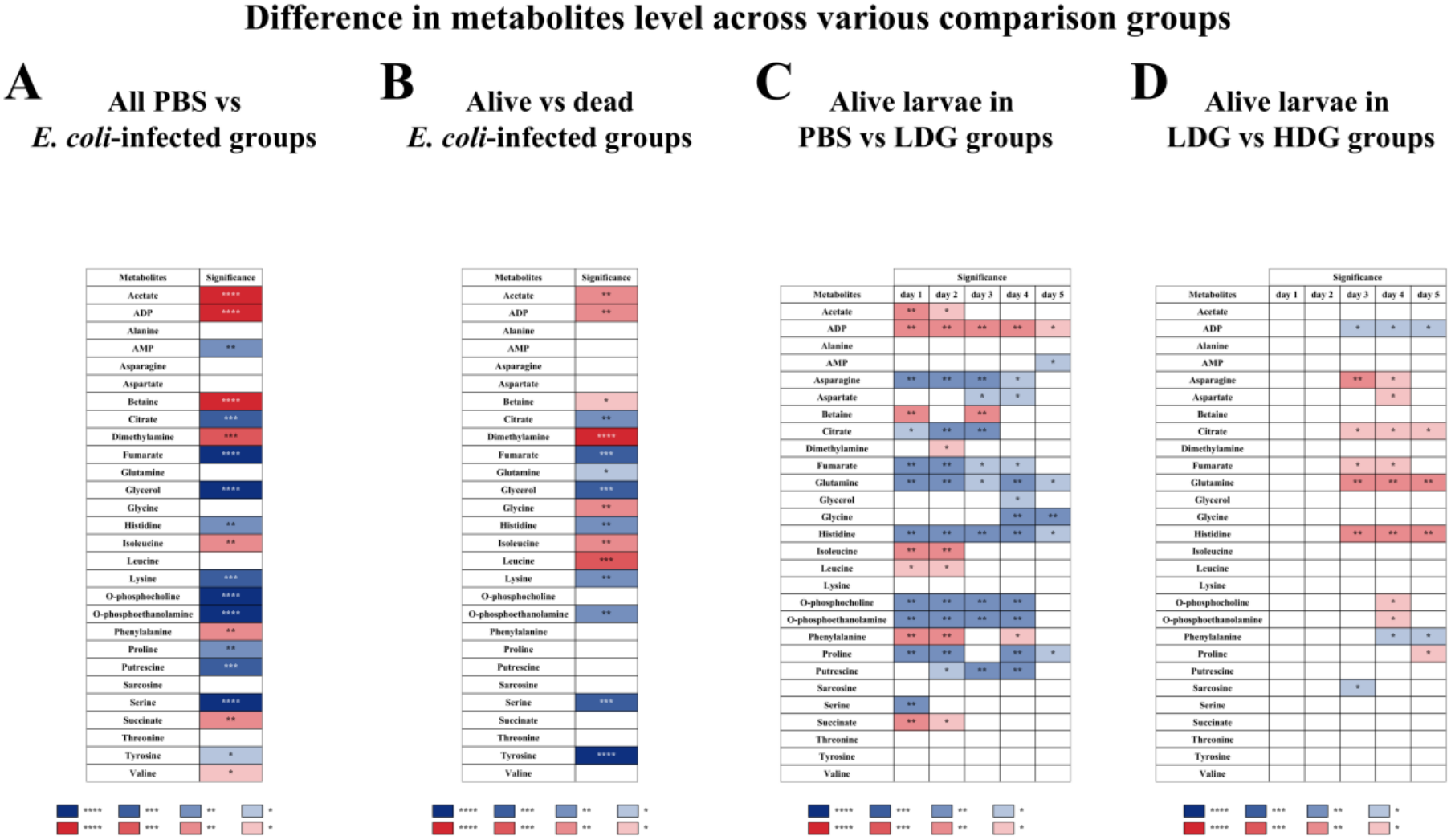
Summarized statistics showing which metabolites changed significantly between groups on varying level of detail. **(A)** Comparison of metabolite level between all PBS-treated larvae and all *E. coli*-treated larvae (LDG and HDG combined). **(B)** Comparison of metabolite level between all alive and dead *E. coli*-infected larvae. **(C)** Comparison of metabolite level between alive larvae treated with PBS control and LDG, separately for each day. **(D)** Comparison of metabolite level between alive larvae in LDG and HDG, separately for each day. Significance is shown as asterisks as follows: p> 0.05 (ns), p ≤ 0.05 (*), p ≤ 0.01 (**), p ≤ 0.001 (***), p ≤ 0.0001 (****). Tiles had been color-coded with varying intensity to reflect strength of significance. Metabolites with higher level in PBS-treated larvae (A, C), alive larvae (B), and LDG (D) had been color coded blue, whereas metabolites with higher level in *E. coli*-infected larva (A), dead larvae (B), LDG (C), and HDG (D) had been color-coded red.

Metabolome differences were also assessed at two levels of comparison: between all E. coli-infected and control larvae, and between living and deceased infected larvae (**Figure 3A-B)**. The statistical results had been summarized in Figure 3, while full statistical results can be reviewed in **Supplementary Data: Tables 1-4**. Of the 28 metabolites analyzed, 20 differed significantly between infected and control larvae, and 16 differed significantly between living and deceased infected larvae (**Figure 3A-B**). Compared with control larvae, infected larvae showed significantly elevated levels of acetate, ADP, betaine, dimethylamine, isoleucine, phenylalanine, succinate and valine, and significantly lower levels of AMP, citrate, fumarate, glycerol, histidine, lysine, *O*-phosphocholine, *O*-phosphoethanolamine, proline, putrescine, serine and tyrosine (**Figure 3A, Supplementary Data Table 1)**. Among infected larvae, those that died showed significantly higher levels of acetate, ADP, betaine, dimethylamine, glycine, isoleucine and leucine, and significantly lower levels of citrate, fumarate, glutamine, glycerol, histidine, lysine, O-phosphoethanolamine, serine and tyrosine than those that remained alive. (**Figure 3B, Supplementary Data Table 2**).

### Specific metabolic alterations in *Escherichia coli*-infected *Galleria mellonella* larvae are also detected in an *Escherichia coli*-fibroblast co-culture

To establish an *in vitro* co-culture model, we first characterized *E. coli* growth, biofilm biomass (crystal violet assay), and metabolic activity (TTC reduction) over 24 h in BHI and RPMI 1640 with 10% FBS media (**Supplementary Data: Figure 3**). Subsequently, *E. coli* was co-cultured with L929 fibroblasts, the bacterial counts and fibroblast viability were monitored over 24 h (**Figure 4A**). At 16 h, bacterial counts in co-culture reached approximately 3.09 × 10⁹ CFU/mL, accompanied by an approximately 40-fold reduction of viable fibroblast cells relative to baseline. Scanning Electron Microscopy and Scanning Laser Confocal Microscopy imaging also showed increased bacterial accumulation, alterations in fibroblast morphology, including cell membrane damage at 16 h compared to 6h **(Figure 4B-C**). These findings supported the selection of this particular time point as representing established infection in the co-culture model.

**Figure 4.**
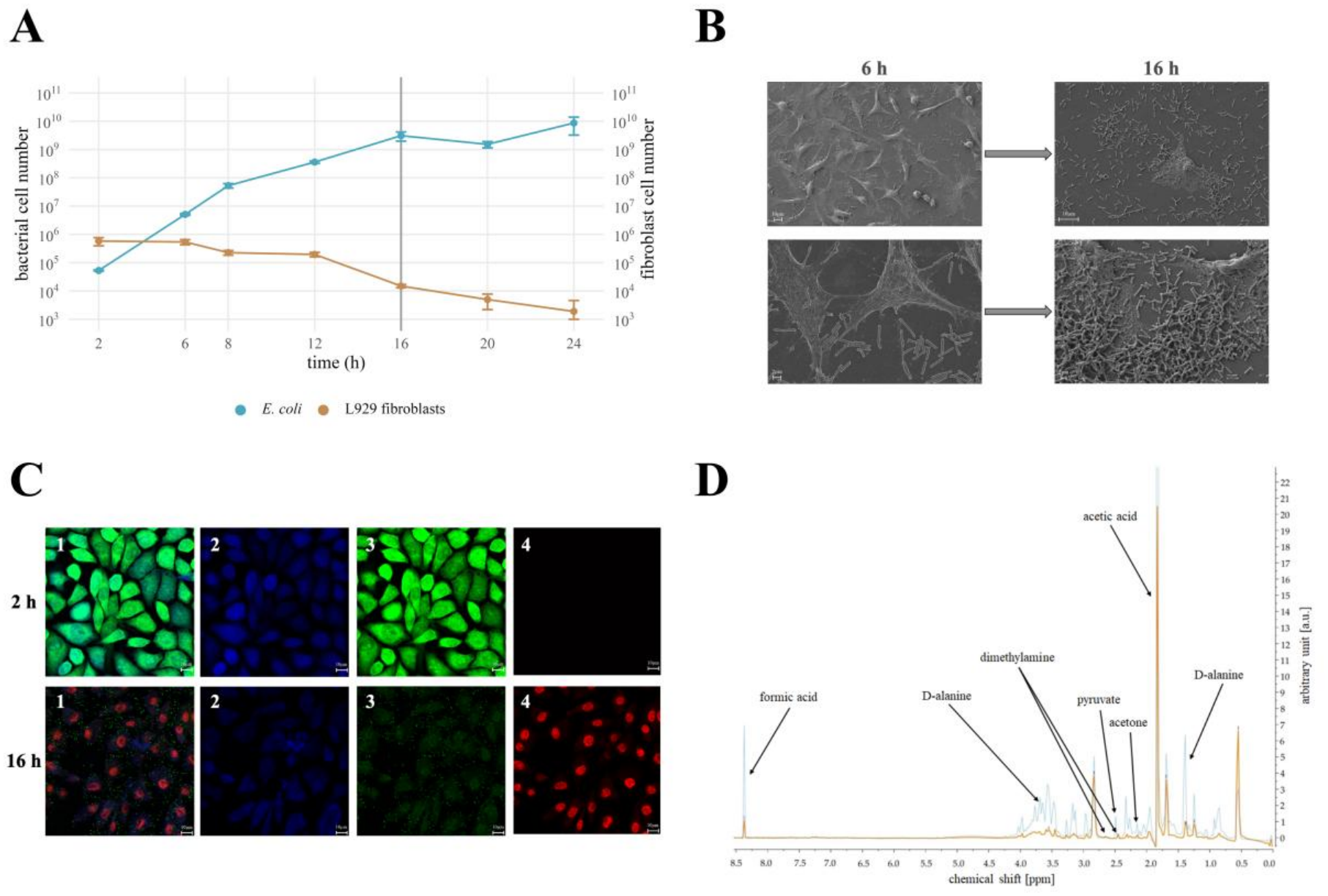
Panel showing proof of concept *in vitro* studies on fibroblast and *E. coli* cells. **(A)** Viability of L929 fibroblasts and *E. coli*, expressed as cell number and CFU/mL, respectively, during a 24-hour co-culture **(B)** Scanning Electron Microscopy (SEM) of *E. coli* and L929 fibroblasts co-culture at 6h and 16h (10 µm scale - top, and 2µm scale - bottom) (The magnification of the images is 1000× for the top left, 2500× for the top right, 5000× for the bottom left, and 5000× for the bottom right.). **(C)** Laser Scanning Confocal Microscopy (LSCM) imaging of *E. coli* and L929 fibroblasts co-culture at 2h and 16h. Cell staining as follows: 1 - merged dyes, 2 - Cell Trace Violet® dye, 3 - Syto9, 4 - propidium iodide. The scale on images is of 10 µm length). **(D)** Annotated Nuclear Magnetic Resonance (NMR) spectrum of *E. coli* biofilms (blue) and *E.* coli and L929 fibroblasts co-culture (orange) after 16 h.

For metabolite analysis, ¹H NMR spectra of culture supernatants were first obtained from mono- and co-cultures (**Supplementary Data: Figure 4**). At 16 h, the co-culture medium showed a stronger acetate signal (1.82 ppm) and weaker signals corresponding to glucose (3.98, 3.81, 3.70, 3.55, 3.47, 3.27, and 3.14 ppm) and aminobutyric acid (2.20 ppm) than the L929 monoculture medium (**Supplementary Data: Figure 5**). At 16 h sampling time, isovaleric acid was detected only in fibroblast monoculture (**Supplementary Data: Figure 6**), while dimethylamine (2.5 and 2.7 ppm) was detected in co-culture only. The strongest signals in the co-culture spectra at 16 h sampling time corresponded to pyruvate, acetone, formic acid, and D-alanine (**Figure 4D**).

## Discussion

The central finding of this study is a dissociation between observable vitality and metabolic status following *E. coli* challenge. Larvae receiving the lower inoculum (LDG) generally retained high vitality scores, whereas those receiving the higher inoculum (HDG) showed marked physiological impairment and more deaths during the first three days (**Figure 1**). Yet the LDG metabolome differed substantially from that of PBS-injected controls, even when mobility, melanization, turgor, and responses to stimuli remained largely preserved (**Figures 2 and 3C**). Thus, overt physiological deterioration and the magnitude of metabolic change were not tightly coupled. This distinction, rather than any single metabolite, is the principal biological observation of the study.

A sustained response to infection may place substantial demands on host metabolism. Studies in insects have linked immune activation and priming to changes in energy allocation and nutrient use [10,15,16]. In *G. mellonella*, humoral responses include antimicrobial peptide (AMP) production, activation of the prophenoloxidase (proPO) cascade, and reactive oxygen species generation, while hemocytes mediate cellular defenses [17]. These processes provide a plausible context for the LDG findings. They do not, however, establish which measured changes arose from the host: whole-larva extracts contain metabolites from host tissues and bacteria, and metabolite abundance alone does not measure metabolic flux.

The strongest LDG signal was a sustained elevation of ADP, reaching approximately 59 times the control level on day 5 (**Figures 2 and 3C**). Such an increase is consistent with altered adenylate metabolism, but it cannot distinguish increased ATP consumption from reduced ATP regeneration or establish mitochondrial dysfunction [18,19]. Acetate levels varied depending on the sampling day and the physiological state of the larvae, rather than rising in parallel with the proportional increase in ADP up to day 5 (**Figure 2**). Although acetate metabolism can change under stress or limited oxygen availability [20], these results do not demonstrate anaerobic metabolism. In contrast, citrate and fumarate were repeatedly reduced in surviving LDG larvae (**Figures 2 and 3C**). Both are linked to central carbon metabolism and may be utilized by host or bacterial cells. Bacterial citrate use, respiration involving alternative electron acceptors, and adaptation to changing oxygen availability have been investigated in other systems [21–25]. Whether any of these processes contributed to the present profiles remains unresolved.

Changes in phospholipid-related metabolites added a second dimension to the LDG profile. *O*-phosphocholine and *O*-phosphoethanolamine were reduced over several sampling days (**Figures 2 and 3C**). As intermediates of membrane phospholipid metabolism, their abundance may change with membrane turnover, cellular stress, or immune activity [26,27]. Glycerol was also lower in LDG larvae at all time points, although these differences were not consistently statistically significant (**Figure 3C**). Its use in host and bacterial carbon metabolism is well documented [28–31]. Neither finding, however, demonstrates mobilization of lipid stores, which was not measured directly.

The amino acid profile showed a similarly selective pattern. Histidine, asparagine, and glutamine were repeatedly reduced in surviving LDG larvae, whereas proline showed a downward tendency in day-specific comparisons (**Figures 2 and 3C**). Lysine was lower in the pooled comparison of infected and control larvae (**Figure 3A**), but this result should not be assigned specifically to LDG. Amino acids can support energy metabolism, host protein synthesis, and bacterial growth. Proline-rich antimicrobial peptides form part of *G. mellonella* innate immunity [10,32], and lysine contributes to the synthesis of immune-related proteins [33,34]. These associations do not show that the measured amino acids were consumed to produce AMPs. Bacterial nutrient acquisition is another possibility. Responses to infection can differ between bacterial strains in *G. mellonella* [35], while host-derived asparagine has been linked to *Enterococcus faecalis* virulence in a separate system [36]. The respective contributions of host utilization and bacterial metabolism cannot be separated here.

LDG larvae thus retained largely preserved vitality while showing alterations in adenylate, carbon, phospholipid-related, and amino acid metabolites (**Figures 1-3**). A related discordance between outward signs and underlying biological activity has been described in biofilm-associated non-healing wounds [2,3]. Although these infection settings differ substantially, both illustrate a discrepancy between observable manifestations and underlying biological processes. The HDG results offer a contrasting view. Early HDG samples included most of the severely impaired and deceased larvae (**Figure 1**), and deceased HDG individuals showed larger metabolic deviations than surviving infected larvae (**Figures 2 and 3B**). Among the clearest changes was a marked reduction in tyrosine in both surviving and deceased HDG larvae (**Figure 2**). Tyrosine supplies the phenoloxidase pathway involved in melanization [34,37,38] and is also a precursor of octopamine, which has been implicated in hemocyte responses in other insects [39]. Its depletion is compatible with altered immune-associated metabolism, but phenoloxidase activity and octopamine were not measured. Leucine and isoleucine were elevated in several deceased HDG individuals (**Figure 2**). These branched-chain amino acids can be affected by changes in protein breakdown and utilization [40]; their accumulation cannot be taken as evidence of bacterial *de novo* synthesis.

The HDG pattern also differed across sampling times. Larvae collected on day 5 had higher vitality scores (**Figure 1B**) and generally smaller metabolite deviations (**Figure 2**) than many early HDG samples. This pattern is compatible with differences in susceptibility among larvae, but it does not establish recovery of the same individuals or clearance of *E. coli*. Different larvae were sampled at each time point, and the selection procedure prioritized deceased or physiologically impaired individuals. The results should therefore be read as group- and sampling-time associations, not individual trajectories. Even with this qualification, the contrast remains: severe outward deterioration was not required for extensive metabolic alteration, and preserved vitality did not imply metabolic stability.

Dimethylamine merits separate consideration. Its abundance was elevated in infected larvae, including LDG individuals, and was especially high in deceased HDG larvae (**Figures 2 and 3A-C**). Injury and stress responses have been well-documented in *G. mellonella* models [17,41,42]. Degradation of nitrogen-containing compounds and continued bacterial metabolism remain plausible sources of dimethylamine. A related signal appeared in the *E. coli*-L929 co-culture: dimethylamine was detected in the supernatant after 16 h (**Figure 4D**), when bacterial counts had increased markedly and fibroblast viability had fallen, with corresponding morphological damage (**Figure 4A-C**). Finding dimethylamine in both experimental settings warrants further testing of its association with bacterial activity or host-cell injury.

The main limitation of this study concerns the source of the measured metabolites. Whole-larva ¹H NMR profiling captures combined metabolic signals from host tissues and bacteria; it cannot assign metabolites to either source or establish pathway flux. The study was designed to relate metabolic profiles to vitality and survival, not to measure bacterial clearance. Parallel counts from independently sampled larvae would help distinguish persistent bacterial activity from its physiological aftermath. Terminal sampling was necessary for metabolomic analysis, so successive sampling times necessarily represented different individuals. The ten-point vitality scale GAME-VIS [14] nevertheless provided standardized, multiparametric scoring of observable condition, and untreated, needle-puncture, and PBS-injected groups helped distinguish infection-associated changes from handling and injection effects (**Figure 1**).

Interpretation of deceased larvae requires particular care. In addition to host autolysis, *E. coli* may remain metabolically active or proliferate after host defenses cease, thereby changing the composition of a whole-larva extract. The present design does not separate changes preceding death from those arising afterward. Several dose-, day-, and survival-specific subgroups contained only one or two larvae (**Figure 2**); moreover, prioritizing deceased or low-vitality larvae for sampling precludes treating sample proportions as population survival estimates.

Finally, the experiments used one *E. coli* reference strain and two inoculum levels; the L929 co-culture extends the observation of dimethylamine to a mammalian-cell setting but does not establish its mechanism or clinical specificity. These boundaries affect mechanistic interpretation, not the directly observed divergence between vitality scores and metabolite profiles.

In *G. mellonella* infected with *E. coli*, preserved vitality did not imply metabolic stability. The lower inoculum produced substantial changes in several metabolite classes despite limited observable impairment, whereas the higher inoculum was associated with early physiological deterioration, death, and a different metabolic pattern. The shared detection of dimethylamine in infected larvae and *E. coli*-fibroblast co-cultures identifies a testable lead, not a validated biomarker. Together, the data show that vitality scoring and metabolomic profiling report different, complementary aspects of infection-an important distinction when outward signs are subtle.

## Materials and Methods

### Experimental design

The study comprised two complementary experimental approaches. First, *G. mellonella* larvae were infected with two inoculum concentrations of *E. coli* to assess survival, physiological responses, and associated metabolic changes. Next, a proof-of-concept *in vitro* model using the same bacterial strain and murine fibroblasts was established to examine whether similar metabolic changes occur in mammalian cells. The experimental workflow is presented in (**Supplementary Data: Figure 7**).

### Escherichia coli strain used in in vitro and in vivo experiments

In both *in vitro* and i*n vivo* experiments, a Gram-negative strain *E. coli* ATCC 25922 was used. The strain was incubated at 37⁰C (Pol-Eko CLN 180L, Poland or Binder BD 115, Germany) for 24 hours on solid Tryptic Soy Agar (TSA) or solid Tryptic Soy Broth (TSB) (Graso Biotech, Poland).

### *Escherichia coli* strain preparation for infection in *Galleria mellonella* larvae

The strain was inoculated into TSB medium and cultured at 37°C for 24 hours (Pol-Eko CLN 180L, Poland). Subsequently, the culture was centrifuged twice at 4000 x *g* for 20 minutes (Hermle Z 323K, Germany), and the bacterial pellet was washed once with 10mL phosphate-buffered saline buffer (PBS) (Chempur, Poland). Then, the pellet was resuspended in PBS to an optical density of approximately 0.15 at OD₆₀₀ (Biosan Photometer DEN-600, Latvia). The suspension was adjusted to 10⁸ CFU/mL (Higher Dose Group - **HDG**) or diluted to 10⁷ CFU/mL (Lower Dose Group - **LDG**). Bacterial concentrations (number of CFU/mL) were confirmed by quantitative plating on TSA, followed by incubation at 37°C for 24 h (CLN 180L, Pol-Eko, Poland).

### Galleria mellonella larvae preparation

*Galleria mellonella* larvae were obtained from a standardized breeding colony maintained by the Platform for Unique Models Application (P.U.M.A.), Department of Translational Technologies, Wroclaw Medical University. Only healthy, actively motile larvae weighing 200-250 mg, with no signs of melanization, mechanical damage, or developmental transition (pupation) were included in the study.

The selected larvae (n = 140) were maintained in Petri dishes at 30°C without food for 24 h before the experiment (incubator IN 115, VWR, Germany). Following this quarantine period, larvae were randomly assigned to the experimental groups.

### Infection of *Galleria mellonella* larvae with two doses of *Escherichia coli*

Larvae assigned to the LDG (n = 30) and HDG (n = 30), received 10 µL of *E. coli* suspension at concentrations of 10⁷ and 10⁸ CFU/mL, corresponding to doses of 10⁵ and 10⁶ CFU per larva, respectively. Suspensions were injected directly into the larval hemocoel using a sterile microsyringe (705RN, Hamilton, USA).

Three control groups were included:

- untreated/naive larvae (n = 20).

- larvae subjected to needle puncture without injection (sham control; n = 20),

- larvae injected with 10 µL of PBS (vehicle control; n = 40),

All groups were subsequently maintained in sterile Petri dishes at 37°C for 5 days (CLN 180L, Pol-Eko, Poland). Daily, 6 larvae from each infected group LDG or HDG; and 4 larvae per each control group were collected for metabolomic analysis. Larval survival and physiological condition in all groups were assessed daily using a predefined ten-point vitality scale GAME-VIS (**Figure 1C**) [14]. In the infected groups, deceased larvae and those in the poorest physiological condition (i.e., those with the lowest scores according to the larval viability scale) were prioritized. All larvae were frozen in liquid nitrogen.

### Metabolite extraction from infected and uninfected *Galleria mellonella* larvae and Escherichia coli cells

Metabolites were extracted from larval samples using a Folch method. Frozen larvae were ground in a mortar under liquid nitrogen. 100 mg of each sample was collected for ¹H NMR metabolomic analysis. The remaining material was stored at -80°C. Samples were thawed on ice and mixed with 500 µL of ice-cold LC-MS grade methanol (≥99.9%, LiChrosolv, Germany and 500 µL of LC-MS grade water (Thermo Scientific Chemicals, USA). Homogenization was performed using 5 mm stainless steel beads (Qiagen, USA) in a TissueLyser™ system (Qiagen, USA) at 50Hz frequency for 10 min. Subsequently, 1000 µL of the homogenate was mixed with an equal volume of ice-cold LC–MS-grade chloroform (LiChrosolv, Germany), shaken vigorously for 3 min (NeoLab, Germany), and centrifuged at 10,000 rpm for 10 minutes to separate the phases (Eppendorf 5418R, Germany). The upper aqueous (600µL) phase was collected and transferred to a fresh tube. The solvent was evaporated using an SpeedVac (Eppendorf, Germany) concentrator at 45°C for 3.5 hours. The dried extract was reconstituted in 650 µL of NMR buffer (pH 7.45), containing 50 mL of LC-MS grade H_2_O; 50 mL of D_2_O (Thermo Scientific Chemicals, USA), and components purchased from Sigma Aldrich, USA: 1107 mg of Na_2_HPO_4_, 263 mg of NaH_2_PO_4_, 5mg of 3-(Trimethylsilyl) propionic acid sodium salt (TSP), and 10 mg of NaN_3_ and vortexed for 1 minute to ensure complete dissolution. After vortexing for 1 min, 600 µL of each sample was transferred to a 5 mm NMR tube (5SP, Armar Chemicals) and stored at 4°C until analysis.

### ^1^H NMR analysis of larval and bacterial metabolite extracts

Proton nuclear magnetic resonance (^1^H NMR) spectra were acquired using a Avance Neo 600 spectrometer operating at 600.22 MHz with an UltraShield™ Plus magnet (Bruker, Germany). Measurements were performed at 297.9965 K (approximately 24.85 °C) using a CPMG (Carr–Purcell–Meiboom–Gill) pulse sequence (cpmgpr1d). Samples were prepared in a mixture of H₂O and D₂O (1:1, v/v). The acquisition parameters included 16 scans and 16 dummy scans, a relaxation delay of 3.5 s, a spectral width of 19.8339 ppm (11,904.76 Hz), and an acquisition time of 2.7525 s. The 90° and 180° pulse durations were 14.89 µs and 29.78 µs, respectively. The CPMG sequence was configured with an echo delay of 1.0 ms and 80 loop repetitions. The receiver dead time was 6.5 µs. Water suppression was achieved by continuous-wave (CW) presaturation during the relaxation delay (d1), with the presaturation frequency set to approximately 4.70 ppm and the power level set to 120 (PL9). Raw spectra were Fourier-transformed and phase-corrected using TopSpin 3.2 (Bruker, Germany), followed by manual baseline correction in MestReNova 14.1.1-24571. Metabolites were identified by spectral fitting against reference libraries using Chenomx NMR Suite 8.5 Professional. Data preprocessing was performed in MATLAB R2024b. Following data matrix generation, spectra were aligned using correlation-optimized warping (COW), normalized by probabilistic quotient normalization (PQN), and subjected to further alignment using the icoshift algorithm.

### Statistical analysis of results obtained from infected/non-infected larvae

Data distributions were examined, and potential outliers were identified using a threshold of 3 x the interquartile range (IQR). Each flagged value was manually reviewed for biological relevance, considering the small sample size, interindividual variability, and differences in physiological status between surviving and deceased larvae. Of the 66 outliers, 19 were retained in the processed dataset as they originated from deceased larvae, and their metabolic profiles could differ substantially from those of surviving individuals.

All statistical analysis and visualizations had been analyzed in R (version 4.5.0). Where applicable, all samples had been marked on scatter plots, with standard error of the mean (SEM). To analyze statistical differences across groups, a non-parametric Kruskal-Wallis test was used. Given the exploratory nature of the study and the limited sample sizes, pairwise comparisons were performed using Dunn’s post hoc test with Bonferroni (control of the family-wise error) and Benjamini-Hochberg (control of the false discovery rate) corrections for multiple testing. Accordingly, both unadjusted and adjusted p-values were reported, allowing exploratory findings to be distinguished from those remaining statistically significant after correction for multiple comparisons. The statistical significance was established at p ≤ 0.05. When applicable, the asterisks correspond to the following levels of statistical significance: (*) = p ≤ 0.05; (**) = p ≤ 0.01; (***) = p ≤ 0.001; (****) = p ≤ 0.0001.

### *Escherichia coli* strain preparation used in *in vitro* biofilm analysis and co-culture tests

The same *E. coli* ATCC 25922 strain used for larval infection was employed in the *in vitro* experiments. Bacteria were cultured in Brain Heart Infusion (BHI) broth (Biomaxima, Poland) for 18 h at 37 °C (Binder BD 115, Germany). The suspension was adjusted to an OD₆₀₀ of 0.15 (DEN-600 photometer, Biosan, Latvia) and serially diluted to 2.5 × 10³ CFU/mL in either BHI or RPMI 1640 (Thermo Fisher Scientific, USA) supplemented with 10% fetal bovine serum (FBS; Biowest, France). Aliquots (2 mL) were transferred into 12-well plates and incubated at 37 °C for 2, 6, 8, 12, 16, 20, or 24 h.

### Determination of *Escherichia coli* biofilm growth curves

To determine bacterial growth curves, suspension from 10 wells per time point were collected and shaken at 300 rpm for 10 min (Thermomixer Eppendorf, Germany). Bacterial counts (CFU/mL) values were determined by quantitative plating on TSA, followed by incubation at 37°C for 24 h (Binder BD 115, Germany).

### Quantification of *Escherichia coli* biofilm biomass using the crystal violet assay

At each sampling times, the culture medium was carefully aspirated from the wells of 96-well plate (TPP Techno Plastic Products, Switzerland) to avoid disrupting the biofilm structure. The remaining biofilm was then dried for 10 min at 37 °C (Binder BD 115, Germany). Each well received 100 µL of a 0.1% crystal violet solution (Alchem, Poland) and was incubated for 15 min at room temperature. After staining, the solution was discarded, and the wells were rinsed three times with 0.9% NaCl. The bound dye was solubilized in 100 µL of 96% ethanol (Alchem, Poland) by shaking at 100 rpm for 10 min on shaker at room temperature (IKA Rocker 3D, Germany). Three 300 µL aliquots of the homogeneous solution from each well were transferred to a new 96-well plate. The absorbance was measured at 580 nm using an EnSpire plate reader (PerkinElmer, USA).

### Quantification of *Escherichia coli* biofilm metabolic activity by 2,3,5-triphenyltetrazolium chloride analysis

At each sampling time, the culture medium was carefully aspirated from 24-well plates (TPP Techno Plastic Products, Switzerland), and the remaining biofilm was dried at 37 °C for 10 min (Binder BD 115, Germany). Each well received 2 mL of 1% TTC solution (Sigma Aldrich, USA) and was incubated at 37 ⁰C for 4h (Binder BD 115, Germany). The TTC solution was then discarded and the resulting triphenylformazan (TPF) was dissolved in 1 mL 96% methanol (POCH, Poland), followed by shaking at 100 rpm for 10 min on shaker at room temperature (IKA Rocker 3D, Germany). Three 300 µL aliquots from each well were transferred to the new 96-well plate. The absorbance was measured at 490 nm using an EnSpire plate reader (PerkinElmer, USA).

### Fibroblast cell line cultivation used in *in vitro* co-culture assay

Murine fibroblast cell line L929 (ATCC, Manassas, VA, USA) were maintained in RPMI 1640 medium supplemented with GlutaMAX™ (Thermo Fisher Scientific, USA) and 10% FBS) without antibiotics. The cells were cultured at 37 °C in a humidified atmosphere containing 5% CO₂ (Binder CB 160, Germany) and passaged twice weekly at a 1:5 splitting ratio, using TrypLE™ Express (Thermo Fisher Scientific, USA) for detachment.

### Preparation and determination of *Escherichia coli* and fibroblast co-cultures

L929 fibroblasts were seeded into 6-well plates at a density of 5 × 10⁵ cells/well and cultured for 16 h at 37 °C in a humidified atmosphere containing 5% CO₂ to obtain confluent monolayers. The monolayers were then inoculated with *E. coli* at an initial concentration of 2.5 × 10³ CFU/mL and incubated for 2, 6, 8, 16, 20, or 24 h. At each time point, fibroblast numbers were determined, and bacterial counts (CFU/mL) were quantified by plating on TSA, followed by incubation at 37 °C for 24 h.

### *Escherichia coli* and co-culture imaging by Scanning Electron Microscopy

For SEM, *E.coli* biofilms and *E.coli*-L929 co-cultures were prepared in 24 and 6 well plates as described above. At the designated time points, samples were fixed with 2,5% glutaraldehyde (Chempur, Poland) and incubated at 4 ⁰C for 24 h, rinsed with 0.1M cacodylic acid buffer (pH = 7.4) and dehydrated through the graded ethanol series (30%, 60%, 80%, 90%, and 99,8%). Dehydrated samples were dried at room temperature for 10 min and coated with a 15 nm carbon layer using a high vacuum sputtering machine Leica EM ACE 600 (LEICA, Germany). Imaging was performed using Zeiss Auriga 60 scanning electron microscope (Carl Zeiss Microscopy, Germany).

### *Escherichia coli* and L929 co-culture imaging by Laser Scanning Confocal Microscopy

For LSCM, co-cultures were prepared in 6-well plates (TPP Techno Plastic Products, Switzerland) with minor modifications to the protocol described above. L929 cells were harvested, centrifuged at 200 × *g* for 5 min at room temperature (Eppendorf 5018, Germany) and labeled with CellTrace™ Violet (Thermo Fisher Scientific, USA) according to the manufacturer’s instruction. Subsequently, cells were seeded onto the glass slides in 6 well plates at 5x10^5^ cells/well. and cultured for 16 hours at 37 ⁰C in humidified atmosphere containing 5% CO_2_. Then, the inoculum of *E. coli* in density of 2.5x10^5^ per well was introduced into the cell monolayer. At designated time points, co-cultures were fixed and stained with Syto9 and iodium propionide using LIVE BacLight™ Bacterial Gram Stain Kit (Thermofisher Scientific, USA), to differentiate live and dead cells. The imagining was performed using an upright confocal microscope Leica SP8. Stacks of confocal 12-bit images with a voxel size of 0.117 × 0.117 × 0.999 μm were acquired using a dry 20x objective (HC PL APO CS2 20x/0.75 DRY). The dyes were excited with laser at different wavelengths: Cell Trace Violet: 405 nm, SYTO-9: 488 nm and 552 PI, and the emission was collected in the range: 413–465 nm, 492–534 nm, and 588– 631 nm, respectively. The acquisition was performed in sequential mode. Images were processed using ImageJ (Fiji).

### Preparation of *Escherichia coli* and L929 mono- and co-culture supernatants for ¹H NMR analysis

At each sampling time, culture media were collected from *E. coli* monocultures, L929 fibroblast monocultures, and co-cultures for metabolic analysis. Samples were centrifuged at 4,000 × *g* for 20 min at 4 °C, except for L929 monoculture samples, which were centrifuged at 200 × *g* (Eppendorf 5018, Germany). The supernatants were mixed with 1mL 99.6% methanol (POCH, Poland) at 4 °C and 700 rpm for 10 min (ThermoMixer, Eppendorf, Germany). Following centrifugation at 12,000 × *g* for 10 min at 4 °C (Eppendorf 5425 R, Germany), 1 mL of each supernatant was evaporated using a CentriVap Benchtop Vacuum Concentrator (Labconco, USA).

### ¹H NMR acquisition and spectral analysis of *Escherichia coli* and L929 mono- and co-cultures

NMR spectra of the samples were recorded using Avance II spectrometer (Bruker, Germany) operating at a proton frequency of 600.58 MHz. All sample spectra were recorded at 300 K by CPMG pulse sequence with water presaturation (Burker notation). For each sample, 256 following scans were collected, relaxation delay of 3.5 s; acquisition time of 2.73 s; TD of 65k; line broadening of 0.3 Hz; SW of 20.01 ppm. The spectra were manually processed-phased and baseline was corrected by Topspin 3.2 software (Bruker, Germany) and referenced to the TSP resonance signal at δ = 0.000 ppm. All spectra were normalized by constant sum. The NMR measured metabolites were obtained as signal integrals of non-overlapping resonances or a cluster of partly overlapping resonances. The metabolites were identified by assignments published in the literature and using Chenomx Profiler (Chenomx NMR Suite (Version 8.5), Chenomx Inc., Canada). All acquired variables were scaled to unit standard deviation.

## Acknowledgements

This research was conducted within the framework of the Pharmaceutical Excellence Initiative 0701 – Non-Healing Wounds (PEI 0701), Wrocław Medical University, Poland. The analyses were performed using resources obtained from Wroclaw Medical University (grant no. SUBZ.D300.26.018).

## Notes

### Competing Interest Statement

The authors have declared no competing interest.

