## Supplemental_file for "Preserved vitality masks metabolic alterations during *Escherichia coli*infection in *Galleria mellonella* larvae"

### Supplementary Data

**Supplementary Data: Movie 1:** Mobility of larva scoring mobility score of 3

**Supplementary Data: Movie 2:** Mobility of larva scoring mobility score of 2

**Supplementary Data: Movie 3:** Mobility of larva scoring mobility score of 1

**Supplementary Data: Movie 4:** Mobility of larva scoring mobility score of 0

**Supplementary Data: Movie 5:** Turgor of larva scoring turgor score of 2

**Supplementary Data: Movie 6:** Turgor of larva scoring turgor score of 1

**Supplementary Data: Movie 7:** Turgor of larva scoring turgor score of 0

**Supplementary Data: Movie 8:** Reaction to stimuli of larva scoring reaction to stimuli score of 1

**Supplementary Data: Movie 9:** Reaction to stimuli of larva scoring reaction to stimuli score of 0

Access to the movies is available in the repository on the website: Data Repository — P.U.M.A. In: ZTT P.U.M.A. [Internet]. Available: https://pumadott.com/en/research

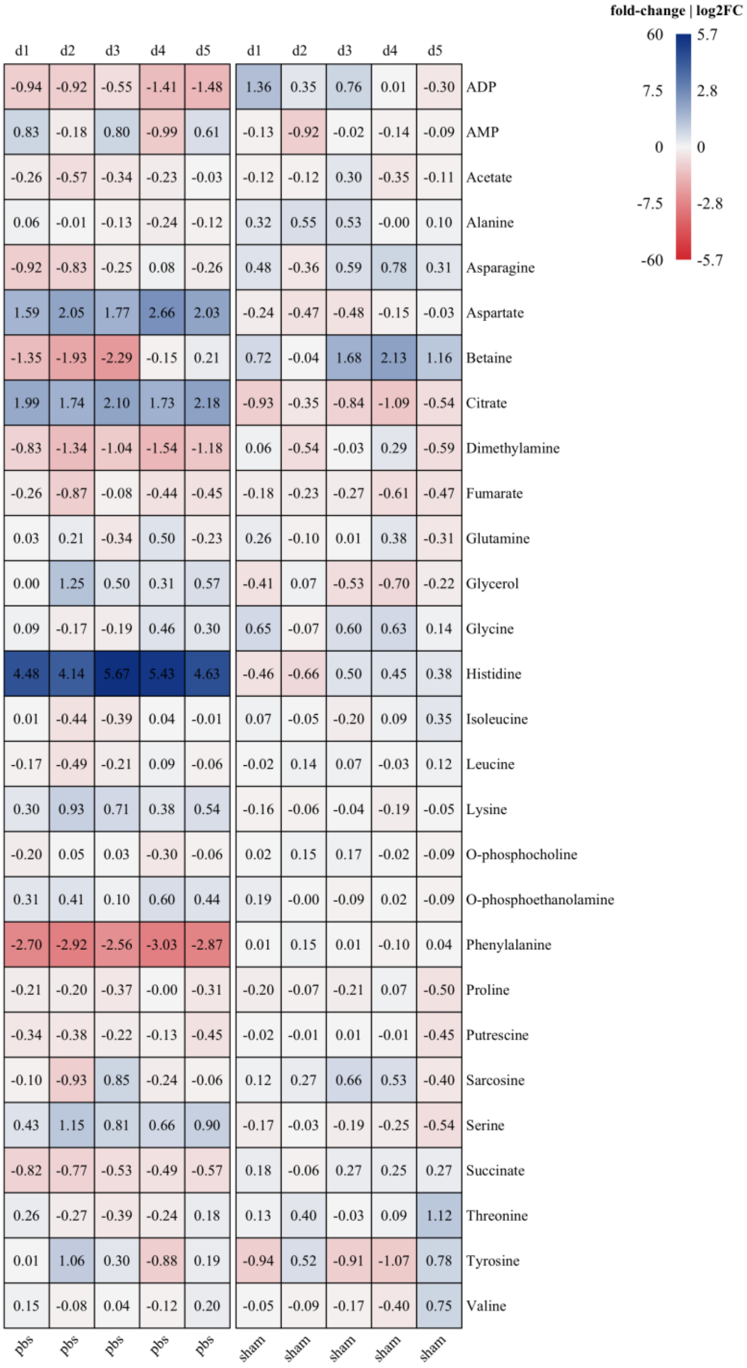


***Supplementary Data: Figure 1.*** **Heatmap showing metabolites changes (expressed as $log_2$) in PBS-injected and sham groups compared to metabolome of untreated larvae.** (**PBS**, phosphate-buffered saline).

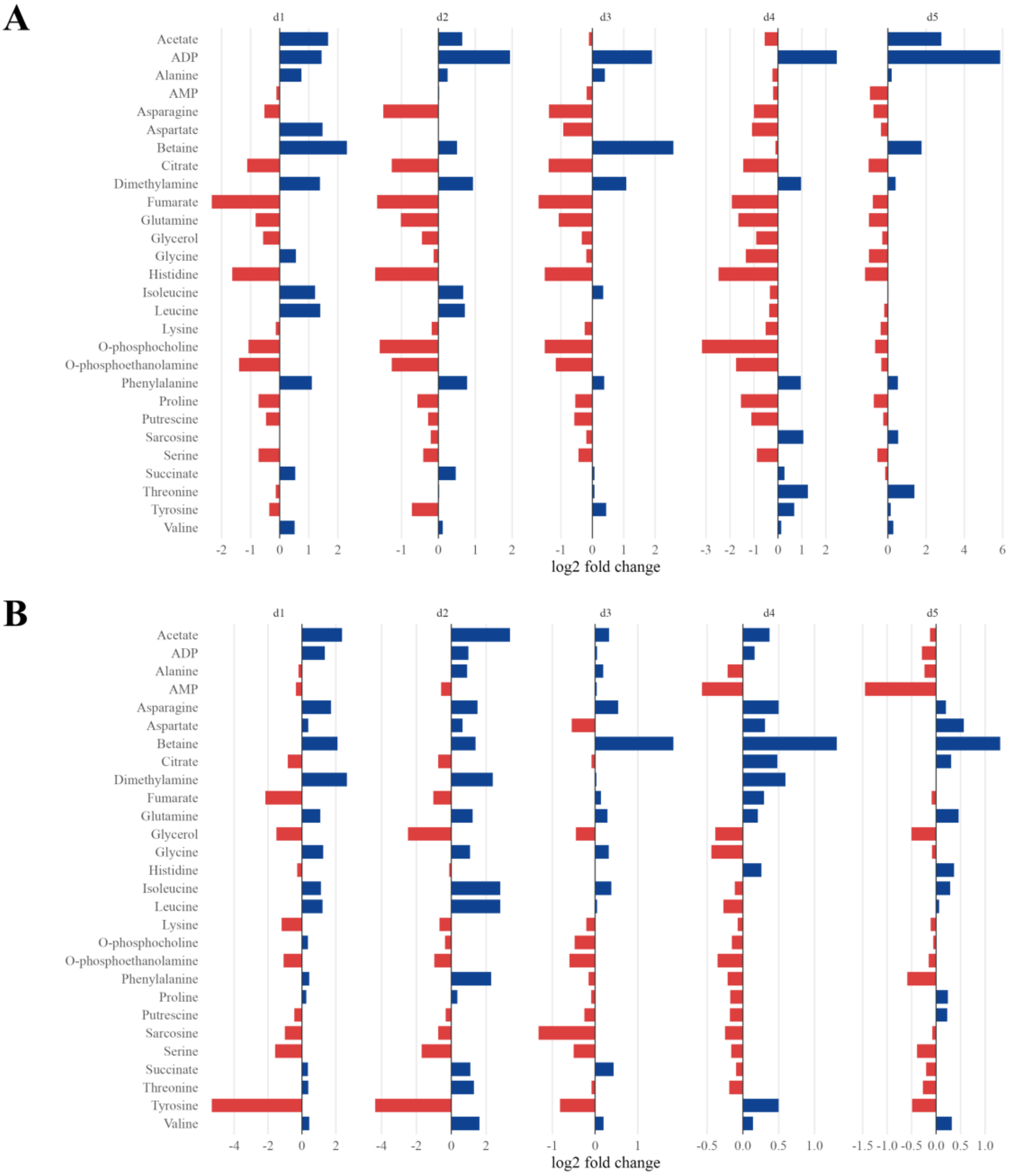


***Supplementary Data: Figure 2.*** **Horizontal barplots showing metabolites changes (expressed as $log_2$) in A.** Low Dose Group **(**LDG) and **B.** High Dose Group (HDG), compared to metabolome of larvae injected with phosphate buffer solution (PBS). The bars are color coded showing an increase in metabolite level compared to PBS control group in blue and a decrease in metabolite level compared to PBS control group in red.

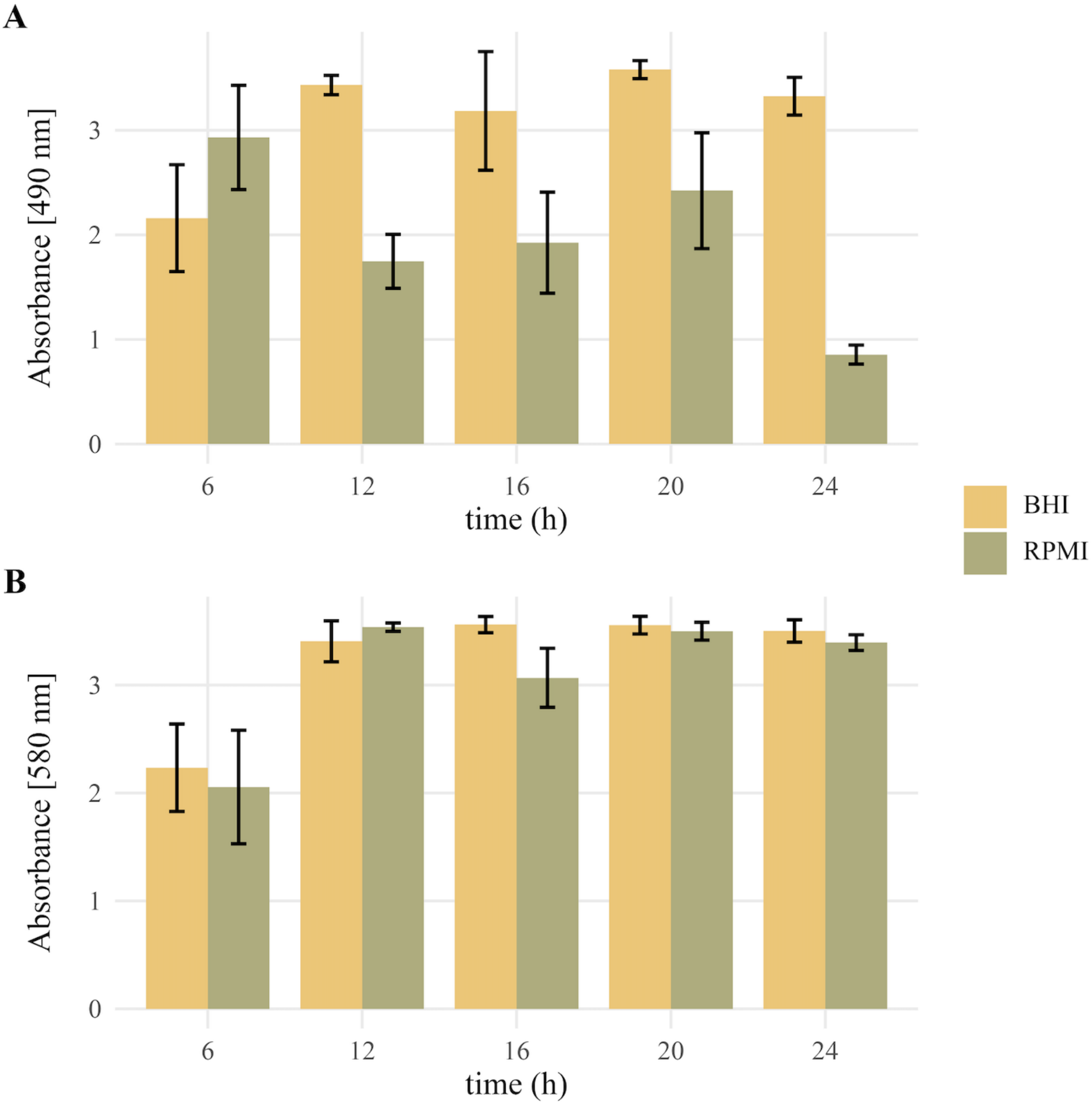



***Supplementary Data: Figure 3.*** **Analysis of the biofilm formation process by *E. coli*.** A: Metabolic activity of *E. coli* biofilm determined by TTC method (absorbance at $\lambda = 490$ nm) during 24 h of cultivation in two different media BHI and RPMI 1640 with the addition of 10% serum (RPMI in the figure). B: Growth dynamics of E. coli biofilm biomass examined using the crystal violet staining method (absorbance at $\lambda = 580$ nm) during 24 h of cultivation in two different media BHI and RPMI 1640 with the addition of 10% serum

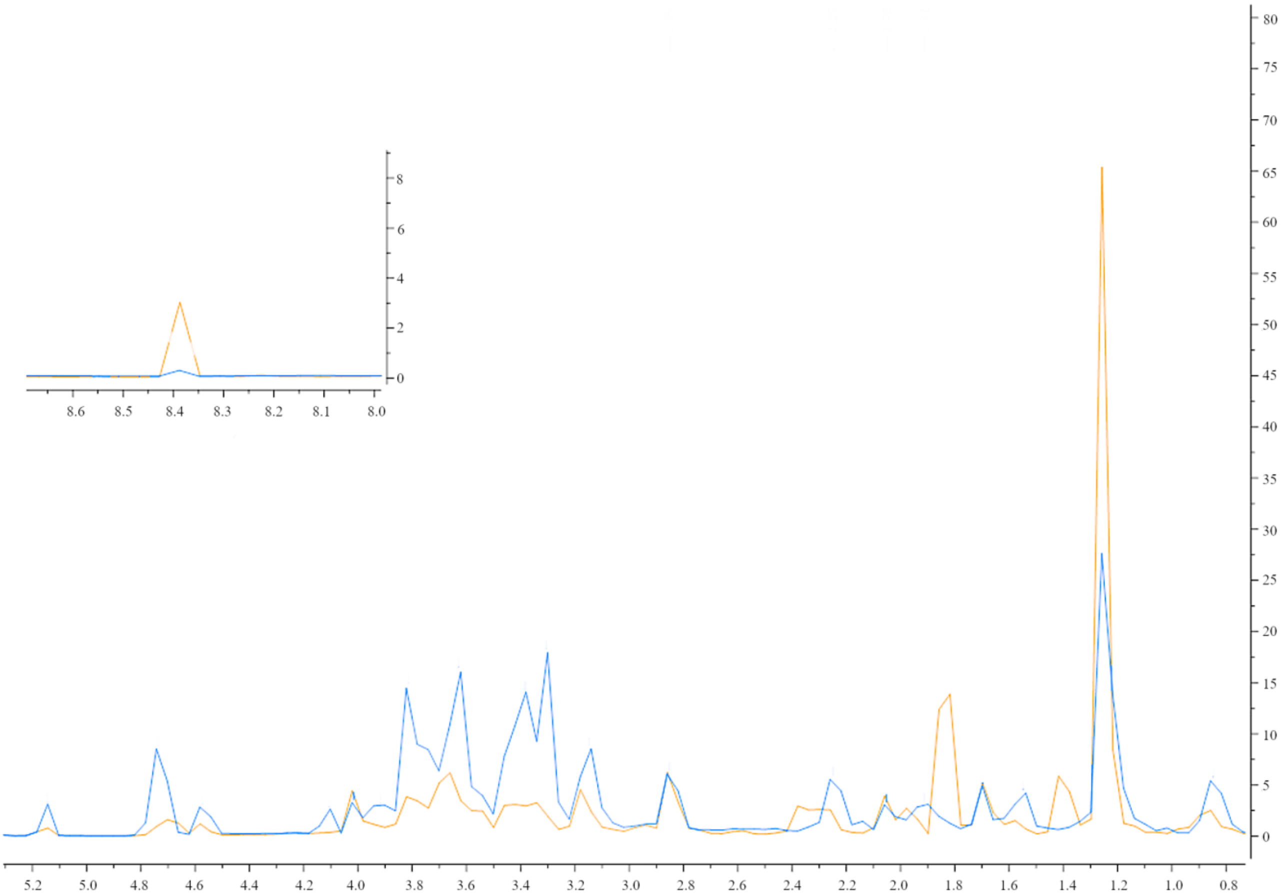



***Supplementary Data: Figure 4.*** $^1H$ NMR spectrum of post-culture medium from 2 and 16 hours of *E. coli* biofilm culture, orange and blue color respectively.

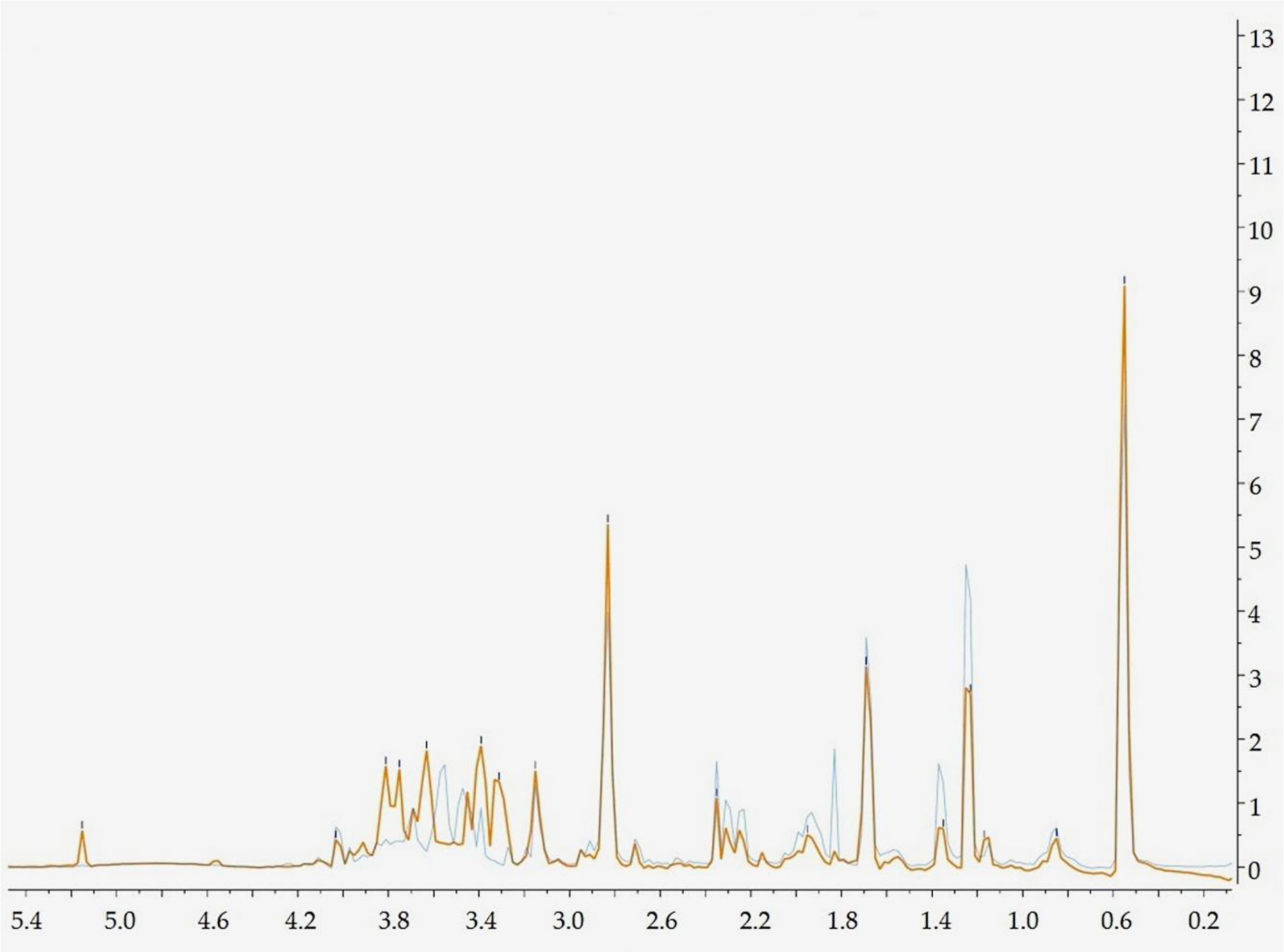


***Supplementary Data: Figure 5.*** $^1H$ NMR spectrum of the post-culture medium after 16 hours of fibroblast culture and the co-culture with *E. coli* biofilm, orange and blue color respectively.

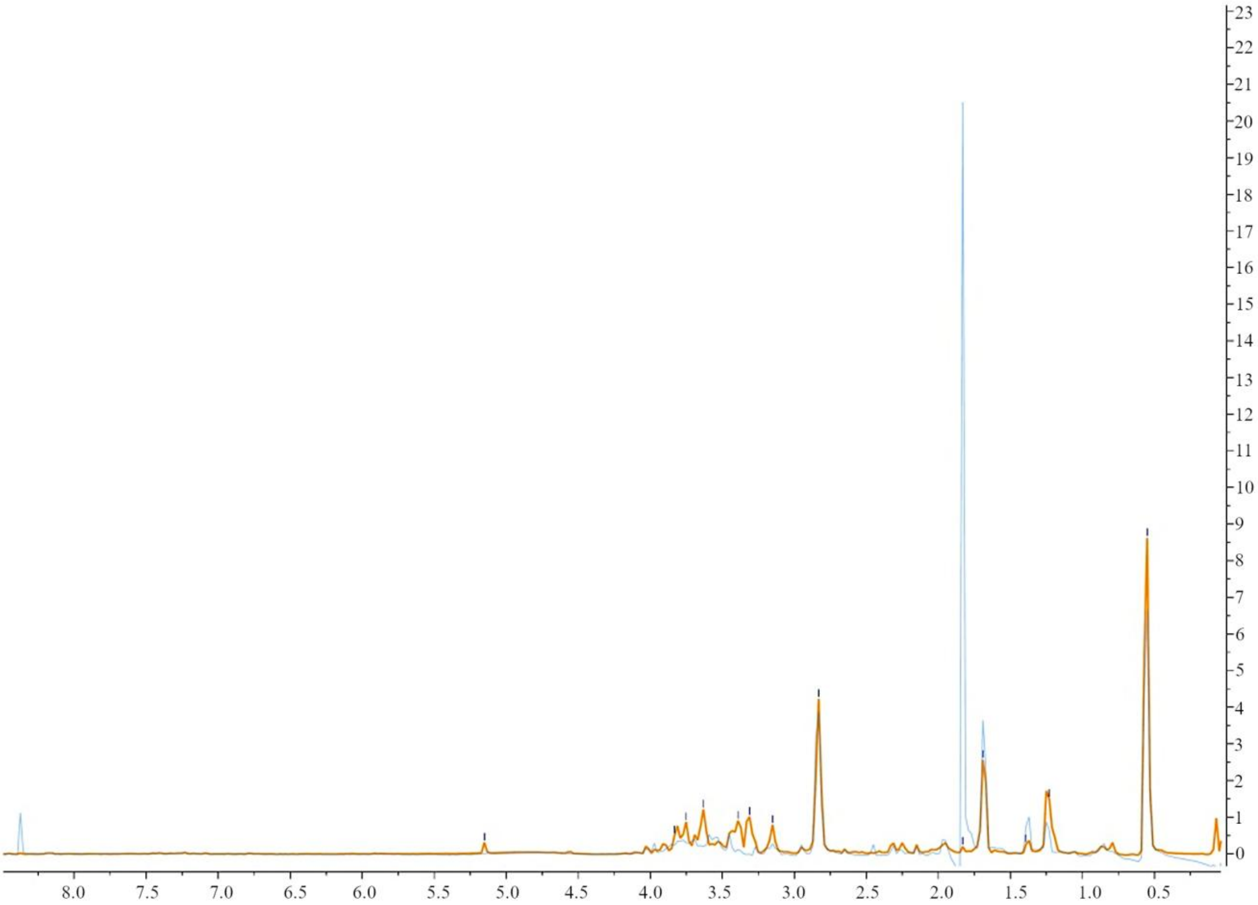


***Supplementary Data: Figure 6.*** $^1H$ NMR spectrum obtained for intracellular metabolites extracted from L929 fibroblast cells (blue) and a co-culture of L929 fibroblasts and *E. coli* (orange) after 16 h of culture.

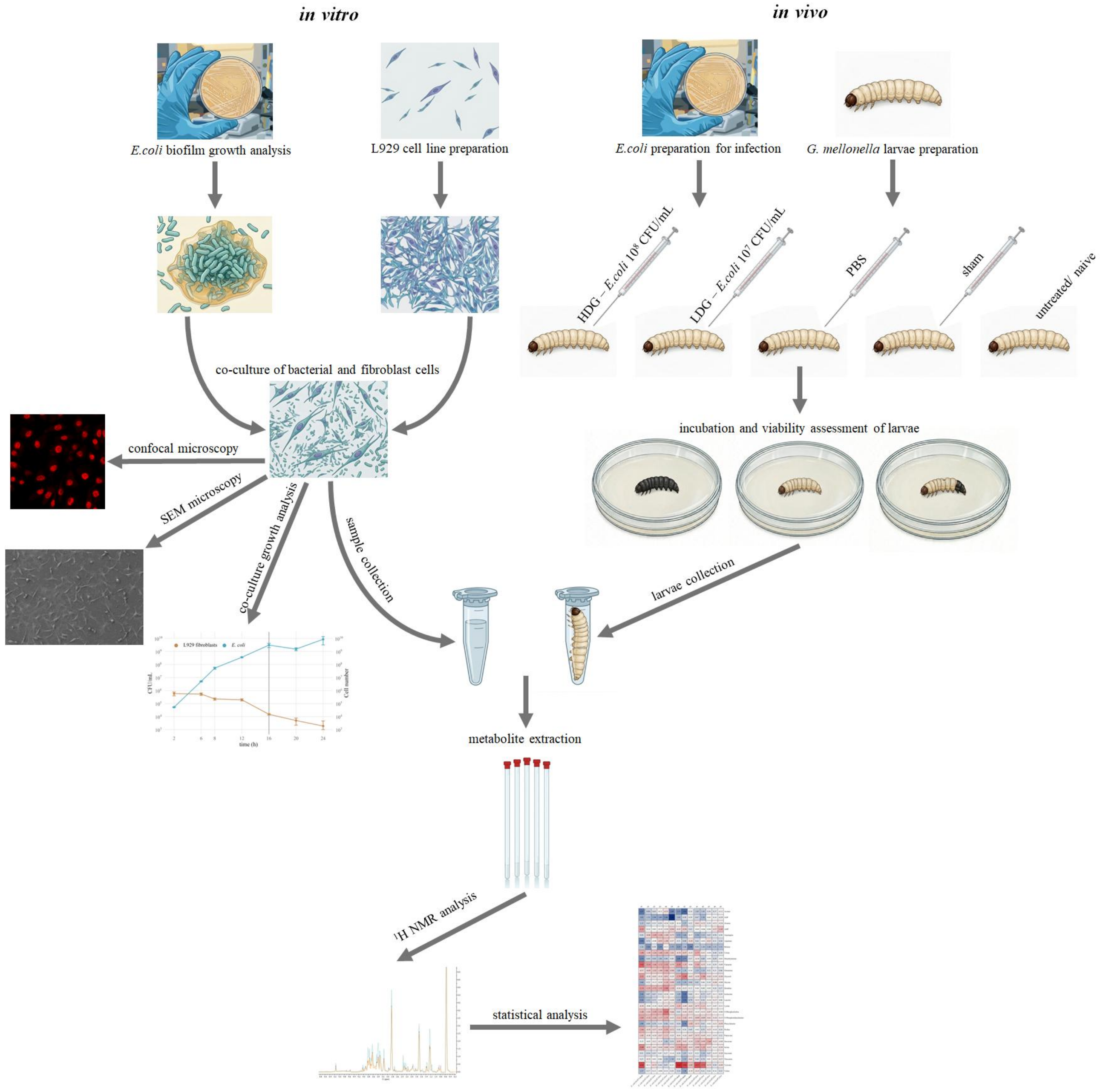


***Supplementary Data: Figure 7.*** **The experimental workflow.**

**Supplementary Data: Table 1:** Comparison of metabolite level between all PBS-treated larvae and all *E. coli*-treated larvae (LDG and HDG combined)

**Supplementary Data: Table 2:** Comparison of metabolite level between all alive and dead *E. coli*-infected larvae.

**Supplementary Data: Table 3:** Comparison of metabolite level between alive larvae treated with PBS control and LDG, separately for each day.

**Supplementary Data: Table 4:** Comparison of metabolite level between alive larvae in LDG and HDG, separately for each day.
